# Butt-seq of sub-cellular fractions reveals dynamics of the full transcriptome

**DOI:** 10.64898/2026.12.23.776394

**Authors:** Terri D. Bryson, Lucas M. Carter, Kami Ahmad, Jorja G. Henikoff, Christine A. Codomo, Luay Almassalha, Steven Henikoff

## Abstract

Butt-seq uses Thermostable Group II Intronic Reverse Transcriptase (TGIRT) for sensitive mapping of nascent RNA 3’-OH ends by template-switching from an RNA/DNA primer. We have modified Butt-seq for increased throughput and for small RNA profiling in archival tissue sections. By applying Butt-seq to nascent, nucleoplasmic and cytoplasmic fractions, we infer export dynamics of microRNAs from human ribosomal DNA tandem arrays, including from rDNA spacer promoters and a non-canonical ∼80-nt foldback RNA from the 5’ External Transcribed Spacer. Depletion of either RNA Polymerase I (Pol1) or RNA polymerase II (Pol2) reduced S-phase-dependent histone transcription from all subcellular fractions in linear proportion to gene expression, suggesting a homeostatic mechanism to maintain stoichiometric balance. Pol2 but not Pol1 depletion uniquely upregulated the H4C3 gene in nucleoplasmic and cytoplasmic fractions, which suggests that co-transcriptional processing of H4C3 RNA feedback regulates histone gene transcription during the cell cycle. Thus, Butt-seq with sub-cellular fractionation detects full transcriptome dynamics and reveals fundamental insights into cell cycle regulation of the histone genes.

**Significance statement:** The authors apply subcellular fractionation to Butt-seq, a method that efficiently captures RNAs upon release from all RNA Polymerases. Butt-seq fractions reveal dynamics of the full transcriptome and identify small structured transcripts from archival samples. Butt-seq fractionation data resolved the export dynamics of an abundant non-canonical small RNA from the 5’ External Transcribed Spacer of the human ribosomal genes processed into an exosome-enriched cancer biomarker. Butt-seq fractionation also identified a single histone H4 gene primary transcript responsible for negative feedback regulation of S-phase-dependent histone synthesis.

## Introduction

Transcriptome profiling by RNA-seq was introduced nearly two decades ago and has since become the most widely used strategy for differential gene expression analysis (1), despite weak correlations (0.3-0.5) between total mRNA abundance and total protein produced (2). In the meantime, several alternative RNA sequencing strategies with additional capabilities have been introduced, including 3’-end poly(A) sequencing for accurate transcript counting (3, 4), run-on transcript sequencing (5–7), nascent RNA sequencing (8–12) and transient transcriptome sequencing (13, 14). Run-on and nascent transcript profiling capture RNAs before multiple processing events obscure the relationship between transcript abundance and transcription itself. Despite the advantages of run-on and nascent transcript profiling, they are not routinely used. For example, a word search of public datasets catalogued in the Gene Expression Omnibus for the term “RNA-seq” over the past year returns ∼50,000 entries, whereas “GRO-seq” (5), “PRO-seq” (6), “NET-seq” (8) and “TT-seq” (13) together account for ∼700 entries, only ∼1% of public RNA-seq datasets. These nascent transcript profiling methods were first introduced ≥10 years ago, during which time, modern epigenomic profiling methods have largely replaced ChIP-seq (15) including ATAC-seq (16), CUT&RUN (17) and CUT&Tag (18), which together account for ∼17,500 datasets versus only ∼9,000 ChIP-seq datasets over the past year. These comparisons encourage application of recent technological advances to promote wider adoption of nascent and 3’-end transcript sequencing.

<u>Bu</u>lk analysis of nascent transcript termini with <u>seq</u>uencing (Butt-seq) is an alternative nascent transcript mapping method that efficiently captures all RNAs as they are being transcribed, including those not detected by standard RNA-seq (19). Standard cDNA synthesis for transcriptomics relies on M-MuLV- or AMV-derived reverse transcriptases (RTs), but Butt-seq uses a Thermostable Group II Intron Reverse Transcriptase (TGIRT) enzyme with attractive features: Instead of priming with a hybridized oligonucleotide, TGIRT primes by template-switching from a double-stranded RNA-DNA hybrid adapter/primer sequence abutted to any exposed RNA 3’-OH end (20). This obviates the need for random priming or 3’ adapter ligation and thereby captures all RNA species with a 3’-OH regardless of their source, and the high processivity of TGIRT relative to retroviral reverse transcriptases improves accuracy (20), while requiring orders-of-magnitude less starting material than is needed for traditional nascent transcript methods (19). Further efficiency is achieved by TGIRT-mediated template-switching at the 5′ end of a new cDNA with a different RNA-DNA hybrid adapter for second strand synthesis, providing duplexed cDNAs with Illumina sequencing adapters ready for PCR and sequencing.

Butt-seq has been applied to Drosophila cells and small numbers of fly heads, requiring only ∼10,000 cells, at least an order-of-magnitude fewer cells than required for similar nascent transcript profiling methods that use retroviral reverse transcriptases (*e.g.* 3’NT (12)). Here, we have applied Butt-seq to mammalian cells and have modified the protocol for high throughput and for application to Formalin-Fixed Paraffin-Embedded (FFPE) sections. To follow the export dynamics of small RNAs produced by the human ribosomal DNA repeats, we have used Butt-seq for mapping chromatin, nucleoplasmic and cytoplasmic RNA fractions, and for following transcriptional dynamics, we have used Auxin-induced Degron (AID) mediated depletion of RNA Polymerases I and II (Pol1 and Pol2). We find that the dynamics of the miR-1275/6724 human spacer promoter microRNA precursor differs from that of a non-canonical ∼80-nt foldback RNA from the 5’ External Transcribed Spacer (5’ ETS) both in sensitivity to RNA Polymerase depletion and to the fate of their exported microRNAs. We also find that histone gene transcription is highly sensitive to AID-mediated depletion of either Pol1 or Pol2 and we identify co-transcriptional processing of H4C3 RNA as the source of histone H4 responsible for negative feedback regulation of histone genes over the cell cycle.

## Results

### A simplified Butt-seq protocol

We performed Butt-seq on HCT116 and K562 cells, following the detailed protocol provided in the original publication by Yu and Rosbash (19). We first prepared nuclei, saving the cytoplasmic fraction, then gently extracted chromatin from the nuclear lysate using a 1M urea, 3% Empigen detergent buffer. We saved both the cytoplasmic and nucleoplasmic supernatants and extracted total RNA from all three fractions for cDNA synthesis, PCR library enrichment and sequencing (**Fig. 1a**). By profiling all three fractions, we obtained a full description of the human transcriptome: RNA Polymerase-bound transcripts for nascent transcription, nucleoplasmic transcripts for processing intermediates, and cytoplasmic RNA for finished transcripts.

**Figure 1:**
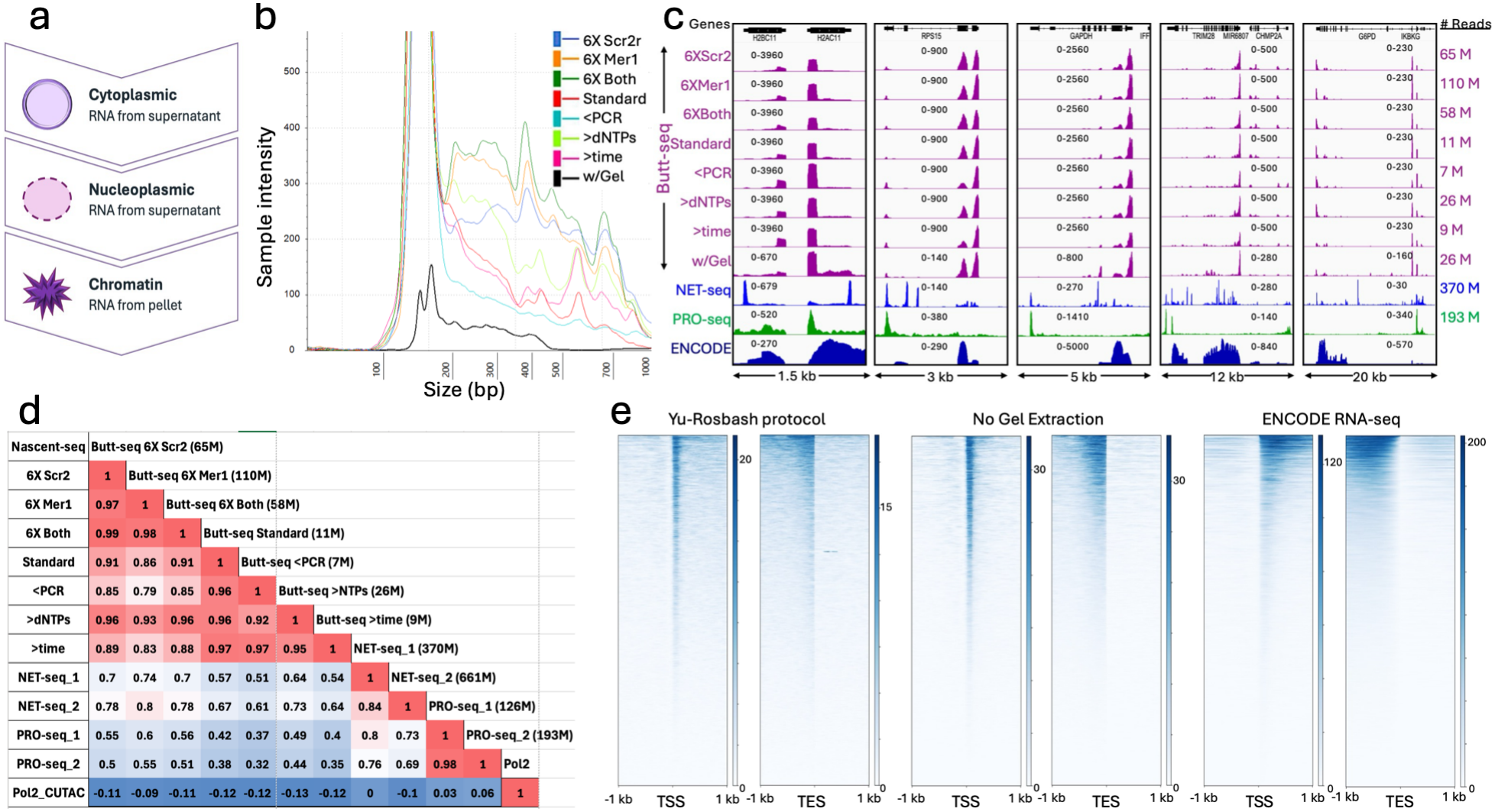
A simplified Butt-seq protocol. **a)** Modified Butt-seq workflow. **b)** Butt-seq library size distributions across adapter-dimer-reduction conditions, assessed by Agilent TapeStation (HSD1000 ScreenTape). **b-c)** Testing of protocol variations: 6XScr2r: first-strand adapter increased; 6XMer1: second-strand adapter increased; 6XBoth: both adapters increased; Standard: Standard first-strand reaction; 11 PCR cycles; < PCR: Increase first-strand time and dNTPs, <PCR: 9 PCR cycles; > dNTPs: Increased first-strand dNTP concentration, 11 PCR cycles. > time: Increased first-strand incubation time at 60°C, 11 PCR cycles; w/Gel: Gel-purified. **c)** Representative gene tracks comparing Butt-seq treatments to one another and to NET-seq, PRO-seq and Pol3 CUT&Tag profiles. **d)** Butt-seq is highly robust to protocol variations. Pearson correlation matrix of the total signal per gene for the 7 non-gel-purified libraries from K562 Butt-seq samples, two replicate DLD-1 PRO-seq samples, one HeLa S3 and one HEK293T NET-seq sample from published studies, and a representative K562 Pol2-Ser5p CUTAC sample. Number of reads mapped to the hg19 genome assembly are indicated on the right in panels (c) and (d). **e)** Tornado heatmap plots showing alignment of the 19,318 protein-coding genes annotated in RefSeq at the Transcriptional Start Site (TSS) and Transcriptional End Site (TES) and ordered by decreasing signal over the ±1-kb span.

The Yu and Rosbash Butt-seq protocol begins with Trizol extraction of chromatin-bound RNA exposing transcript 3’-OH ends for TGIRT-catalyzed first-strand cDNA synthesis. A drawback of this protocol is that gel purification is required to remove excess RNA/DNA TGIRT hybrid adapters used for both first strand and second strand synthesis caused by “bubble” artifacts during PCR. We attempted to minimize this artifact by adjusting adapter concentrations, reducing either TGIRT incubation times or NTP concentrations, and by varying PCR cycle numbers. However, we observed almost no difference in the post-PCR adapter peak by Tapestation capillary gel analysis of libraries (**Fig. 1b**). Upon sequencing these samples in parallel with a gel-purified sample, we observed very similar genomic profiles, with somewhat better peak definition for the non-gel-purified samples (**Fig. 1c**). The 40% deeper sequencing that was required by omitting the gel purification step cost ∼$10 more based on $1 per million single-end 100-nt reads but makes possible high-throughput implementation, a trade-off that becomes increasingly favorable at larger scale and with decreasing sequencing costs. These profiles were distinct from the profiles for PRO-seq run-on sequencing, NET-seq nascent transcript sequencing and total RNA sequencing from the ENCODE project (**Fig. 1c**). We attribute these differences between Butt-seq fractions and widely used RNA sequencing strategies to the capture of all RNAs using TGIRT template-switching as opposed to priming from a 3’-ligated linker sequence (PRO-seq and NET-seq) or from random hexamers (ENCODE).

Despite protocol variations in producing the seven different libraries used in our optimization tests, the median Pearson correlation was 0.93 (**Fig. 1d**). This high concordance between samples using RNA from only ∼2,000-8,000 HCT116 cells (**Table S1**) was much higher than between NET-seq datasets from ∼10,000,000 HeLa S3 and HEK293T cells (0.84) per sample (21). Correlations between the three Butt-seq samples with >50 million reads (0.98) was comparable to the correlation between PRO-seq DLD-1 replicate pairs from ∼1 million cells (7) and ∼150 million reads, confirming the exceptionally high sensitivity and reproducibility of Butt-seq (19). Much lower median correlations seen between Butt-seq, NET-seq and PRO-seq (0.46-0.75) may be attributable to the fact that Butt-seq and NET-seq are 3’-end biased to different extents and PRO-seq detects promoter-proximally paused Pol2, so that peaks often do not overlap between modalities. (**Fig. 1c**).

TGIRT-generated fragments typically align with the 3’ end of annotated genes and extend towards the 5’ end, sometimes to the next exon as for the RPS15 ribosomal protein gene (**Fig. 1c**, second panel). Intronless S-phase-dependent histone genes are exceptional in showing only a 5’ peak (**Fig. 1c**, first panel), reflecting the high concentration of paused Pol2 and transcription bubbles over histone gene promoters (22). These strong 5’- and 3’-end biases of Butt-seq contrast with standard RNA-seq from the ENCODE project, where fragmentation of oligo(dT)-primed mRNAs after rRNA depletion results in nearly uniform coverage of exons. These strong end biases can be seen when Transcription Start Sites (TSSs) and Transcriptional End Sites (TESs) are aligned for all annotated human mRNAs (**Fig. 1e**). The high concentration of signal in peaks improves detection over background with less read coverage relative to standard RNA-seq where the signal is relatively uniformly distributed, a feature that Butt-seq shares with dedicated 3’-end RNA-seq protocols (23). However, unlike standard 3’ poly(A) sequencing protocols that prime with oligo(dT), the strong signal at the precise 3’ ends of Butt-seq nascent transcripts likely reveals Pol2 3’-end pausing that is known to occur prior to polyadenylation in all eukaryotes (24). We conclude that Butt-seq provides high-quality transcriptome data, with a simplified protocol that makes possible adaptation for high-throughput automation following extraction of chromatin-bound RNA.

### Profiling of small foldback RNAs in FFPEs using Butt-seq

FFPEs are especially challenging for RNA sequencing methods, in that cross-linking damages DNA and RNA, and RNA degrades in storage, such that after several years, high-quality RNA-seq data may not be possible for paraffin blocks stored under ambient conditions. To our knowledge, no nascent transcript mapping method has been successfully applied to FFPEs. For a stringent test of TGIRT’s 3’-OH template-switching activity and high processivity, we focused on highly structured small foldback RNAs, the 121-nt 5S rRNA transcribed by RNA Polymerase III (Pol3) and the 190-nt U2 small nuclear RNA (snRNA) transcribed by Pol2 (**Fig. S1**). We performed the Yu and Rosbash protocol on three transgene-driven mouse brain tumors prepared from ∼3-year-old paraffin blocks as 10 µm sections on slides that had been stored at ambient temperature for >2 years (25). We aligned the reads to the mouse mm10 genome assembly and compared the results to published PRO-seq (7) and NET-seq (21) data. This revealed very similar profiles for all Butt-seq samples over the tandem 5S rRNA gene repeats, with paired-end 50-nt (PE50) signal spanning the entire 121 nucleotides of each active transcription unit (**Fig. 2a**). End-to-end read coverage was also seen for the heterogenous cluster of five 190-nt U2 snRNAs on mouse Chromosome 11 for both total RNA and rRNA-depleted samples (**Fig. 2b**). Although we estimate that RNA from the equivalent of ∼100,000 cells from FFPE slides was used for each sample (**Table S1**), signal coverage for the U2 snRNA genes was comparable to coverage from fresh frozen 1-10 million embryonic stem cells (ESCs) used for the PRO-seq and NET-seq data.

**Figure 2:**
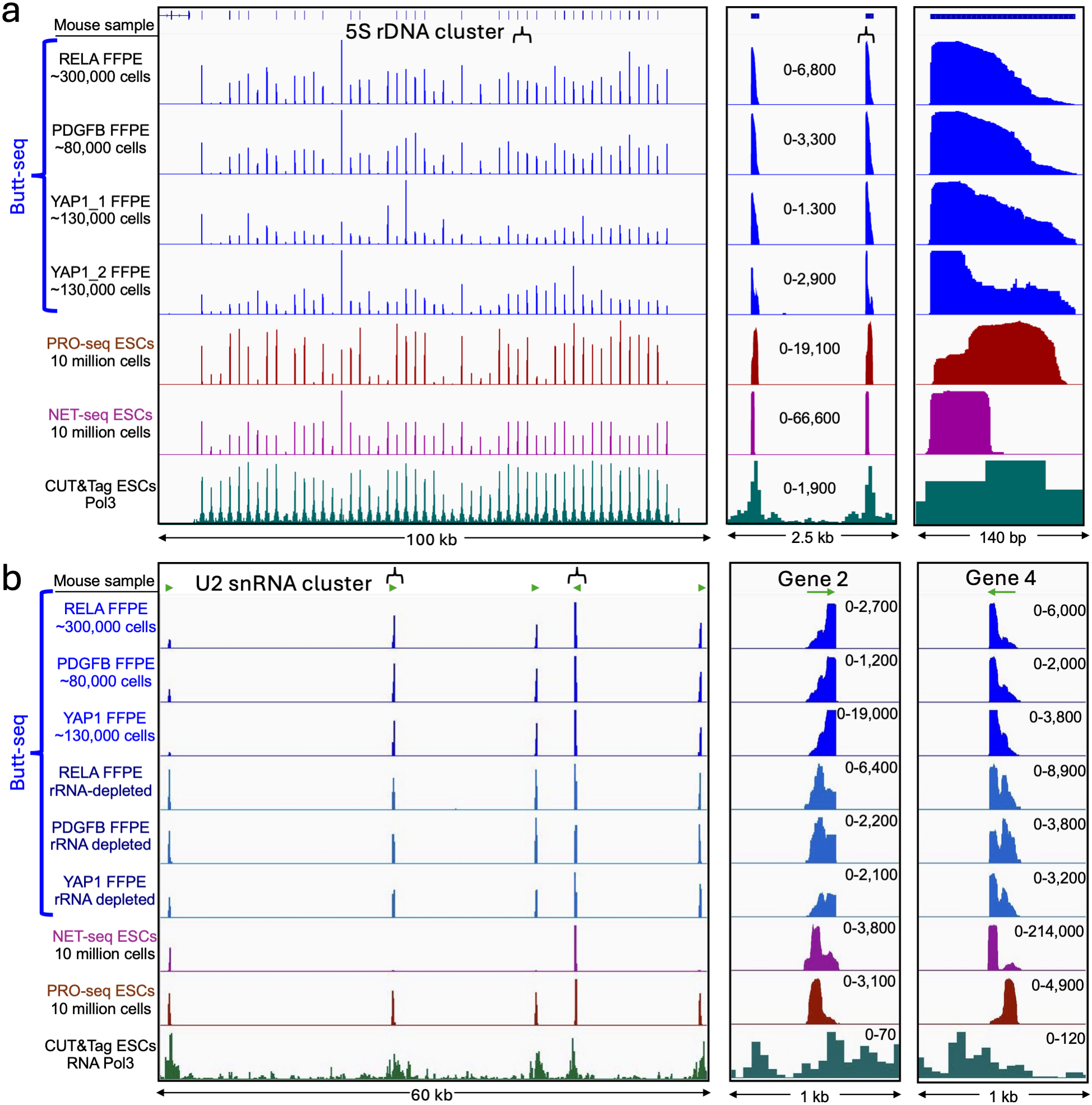
Efficient nascent transcript profiling of small foldback RNAs in FFPEs using Butt-seq. Butt-seq was performed on three different mouse brain tumor sections (**Table S1**) and tracks compared to tracks from public PRO-seq, NET-seq and CUT&Tag datasets from mouse ESCs. **a)** The 5S rRNA tandem gene cluster on mouse Chr8:123,530,859-123,630,857 of the mm10 genome build, showing the full cluster (left), zooming in on a representative region spanning two genes (middle) and spanning one gene (right). **b)** The U2 snRNA cluster on mouse Chromosome 17: 44,110,044-44,170,042, showing the full cluster (left), zooming in on Genes 2 (– strand, middle) and Gene 4 (+ strand, right). Similar results were obtained for rRNA-depleted and untreated samples at the U2 gene cluster.

In contrast to the strong Butt-seq signals seen for 5S and U2 RNAs, protein-coding transcripts showed weak, variable signals, especially for longer genes (**Fig. S2**). These low yields of mRNA precursors may be attributable to formalin damage and degradation during storage, whereas the high processivity of TGIRT is ideal for small stable highly structured RNAs. We conclude that Butt-seq is a robust transcriptome profiling method for small foldback RNAs but may not yet be suitable for protein-coding RNAs in FFPE thin sections.

### Butt-seq of subcellular fractions detects export of small RNAs from rDNA arrays

By analyzing published PRO-seq and NET-seq data we recently reported high-level transcription of foldback microRNA genes from the human ribosomal RNA spacer promoter and within the 5’ ETS (26). The single 50-nt spacer promoter precursor for miR-1275 and miR-6724 was detected at exceptionally high levels in PRO-seq and PRO-cap data. Abundance of both miR-1275 and miR-6724 was confirmed by detection of these two processed microRNAs at high levels in tissues, plasma and urine in multiple cancer biomarker studies. However, the miR-1275/6724 precursor was barely detectable in NET-seq data and not detected at all in TT-seq nuclear or cytoplasmic fractions in pulse-chase data (14), suggesting release of the full-length precursor from an RNA Polymerase, in contrast to ordinary microRNAs, which are cleaved from the primary transcript by the Drosha RNase III subunit of the Microprocessor complex during transcription by Pol2.

To follow the rapid processing and export of miR-1275/6724, we performed Butt-seq on the chromatin, cytoplasmic and nucleoplasmic fractions. As was the case for NET-seq, we detected low levels of miR-1275/6724, consistent with rapid release of the full-length transcript from RNA Polymerase (**Fig. 3a** and **Fig. S3a, d**). This supports our earlier finding that microRNA precursors from the rDNA repeats are not dependent on the Microprocessor complex or Dicer to be processed into ∼22-nt microRNAs (26). The nucleoplasmic and cytoplasmic fractions showed ∼10-fold lower levels of the full-length transcript than the chromatin fraction in K562 cells, suggesting release of the unprocessed primary transcript and retention for nuclear and/or cytoplasmic function, with the remainder released from the cell, accounting for the high levels of miR-1275 and miR-6724 in plasma (26).

**Figure 3:**
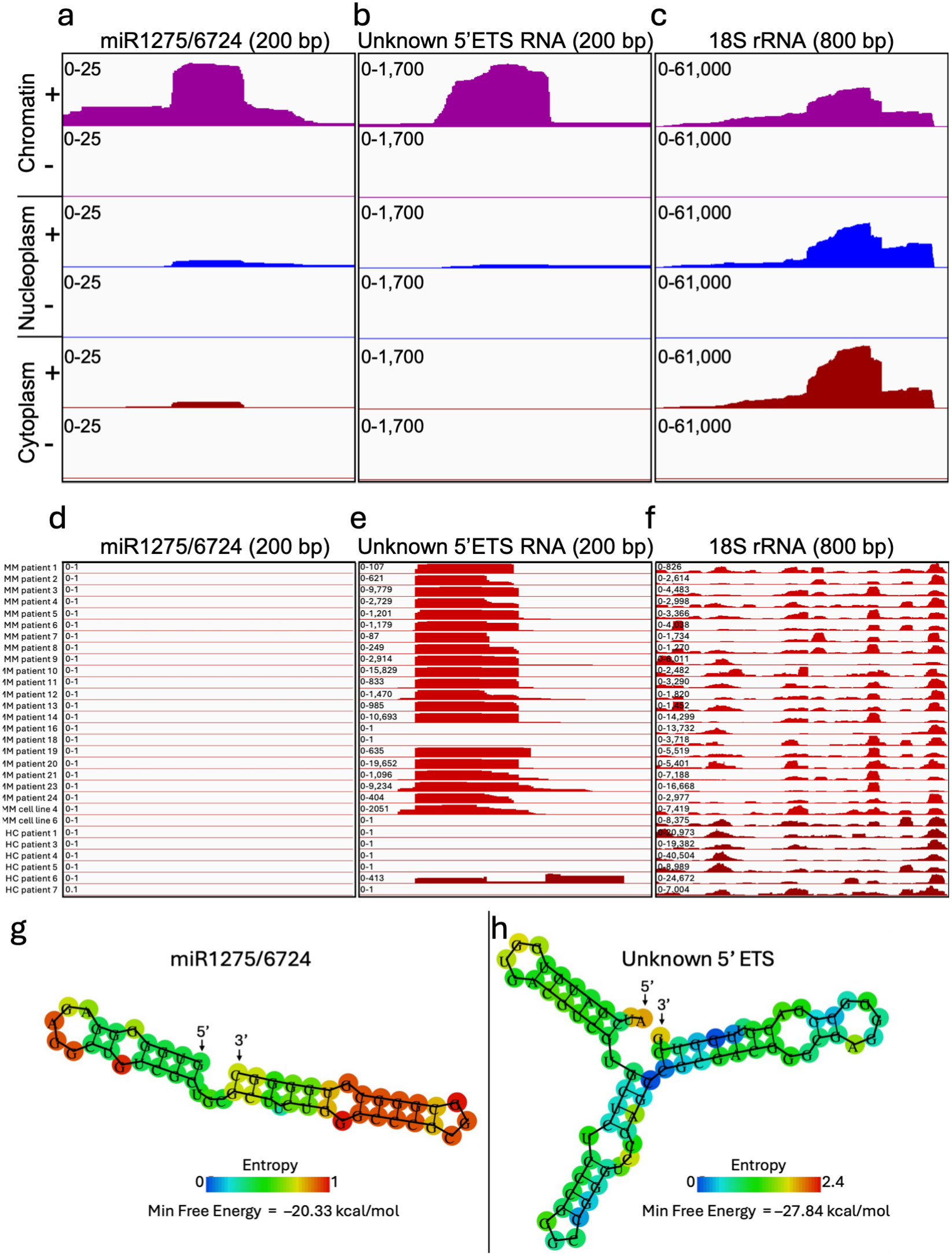
Butt-seq of subcellular fractions detects export of small RNAs from rDNA arrays. a-c) Butt-seq subcellular fractions from K562 cells show reduced spacer promoter signal from both nucleoplasm and cytoplasm, reduced 5’ETS ∼80-nt foldback RNA from the nucleoplasm and absence from the cytoplasm, with retention of 18S signal in the nucleoplasm and increase in the cytoplasm. Similar results were observed for HCT116 cells (**Fig. S3**). **d-f)** Purified exosomes show no detectable spacer promoter transcripts but abundant processed RNAs from the 5’ side of the ∼80-nt foldback transcript in multiple myeloma (MM) patient samples, comparable in abundance to the 18S rRNA exosome degradation products. **g-h)** RNA-fold structure predictions for miR1275/6724 and the ∼80-nt foldback RNA.

We had previously described ten putative microRNA precursors in the 5’ETS, similar to miR-1275/6724 in showing base-pair structures over their full length (26). Most were more abundant than miR-1275/6724 in NET-seq data, with only slight increases in PRO-seq and PRO-cap data relative to the background of spacer 47S transcription undergoing rapid processing to produce stable 18S, 5.8S and 28S ribosomal RNA subunits. The most abundant of these 5’ETS putative microRNA precursors in NET-seq data was an unannotated ∼80-nt foldback RNA, which was 2-3 orders-of-magnitude more abundant than miR-1275/6724, but not detectable above flanking 5’ETS run-on transcript background using PRO-seq or PRO-cap. This ∼80-nt 5’ETS RNA was also exceptionally abundant in Butt-seq data, two orders-of-magnitude more abundant than miR-1275/6724 and most other 5’ETS putative microRNA precursors (**Fig. 3b** and **Fig. S3b, e**). This RNA was almost undetectable in both the nucleoplasmic and cytoplasmic fractions, indicating rapid export from cells. In contrast, Butt-seq nascent transcripts from within the 18S rDNA region were at similar levels in subcellular fractions (**Fig. 3c** and **Fig. S3c, f**). We conclude that Butt-seq fractions can be used to infer export of small RNAs from nucleus to the cytoplasm and out of the cell.

Although the non-canonical ∼80-nt 5’ETS transcript has not been annotated in small RNA databases such as miRBase (27) or RNA Central (https://rnacentral.org/), we were able to detect these sequences using BLAST to search public datasets from a study of RNA extracted from exosomes purified from 24 multiple myeloma (MM) patients, 7 healthy control donors and 2 cell lines (28). None of the patient, donor or cell line samples revealed evidence for miR1275/6724 (**Fig. 3d**), consistent with rapid export of these two processed spacer promoter microRNAs into human plasma and urine where they are found to be abundant cancer biomarkers (26). In contrast, bone marrow aspirates from 22 of the 24 MM patients but only one of the healthy donors showed an abundant small RNA product derived from the 5’ portion of the ∼80-nt unknown foldback RNA, a circumstance expected to occur by chance at *p* = 0.0004 (Mann-Whitney U-test) (**Fig. 3e**). As fragment levels are similar to levels of 18S-derived fragments (**Fig. 3f**), we conclude that this previously unknown non-canonical small foldback RNA is an abundant circulating biomarker for multiple myeloma that is processed and exported in exosomes, which are lipid nanoparticles that remove non-functional RNA fragments processed from primary transcripts.

### The non-canonical ∼80-nt foldback transcript requires Pol1

Our previous analysis of high-resolution DFF-ChIP data (29) revealed that the human rDNA spacer promoter is immediately flanked by CTCF, and CTCF depletion caused marked reduction in the miR-1275/6724 PRO-seq signal with little effect on 47S rRNA transcription (26). As DFF-ChIP profiles also show that both the spacer and 47S promoters are similarly occupied by TBP, Mediator, DSIF and NELF, it seemed possible that either Pol1 or Pol2 is responsible for small RNA transcription. Only Pol3 could be excluded as Pol3 inhibitors caused increases in spacer promoter and 5’ETS small RNAs (26). Furthermore, determining which of the other two RNA Polymerases is responsible is complicated by the presence of silenced rRNA copies in addition to the transcriptionally active copies that are depleted of nucleosomes in animal cells by the UBF transcription factor (30, 31). To identify whether Pol1 or Pol2 is responsible for spacer promoter and 5’ETS small RNAs, we depleted each of them for 6 hours in HCT116 cells encoding an auxin-inducible degron and compared the auxin-induced profiles to those produced by uninduced control cells.

We first evaluated the genome-wide effects of Pol1 and Pol2 AID-mediated depletions on ∼20,000 annotated protein-coding genes by plotting the difference in genome-normalized total base-pair counts as a function of the average signal and observed only very minor reductions for Auxin-treated Pol1 for all three subfractions (**Fig. 4a**). Auxin-induced degradation of Pol2 showed an ∼50% reduction in signal around the TSS in the chromatin fraction, and an ∼30% increase in the nucleoplasmic fraction with only a minor reduction in the cytoplasmic fraction.

**Figure 4:**
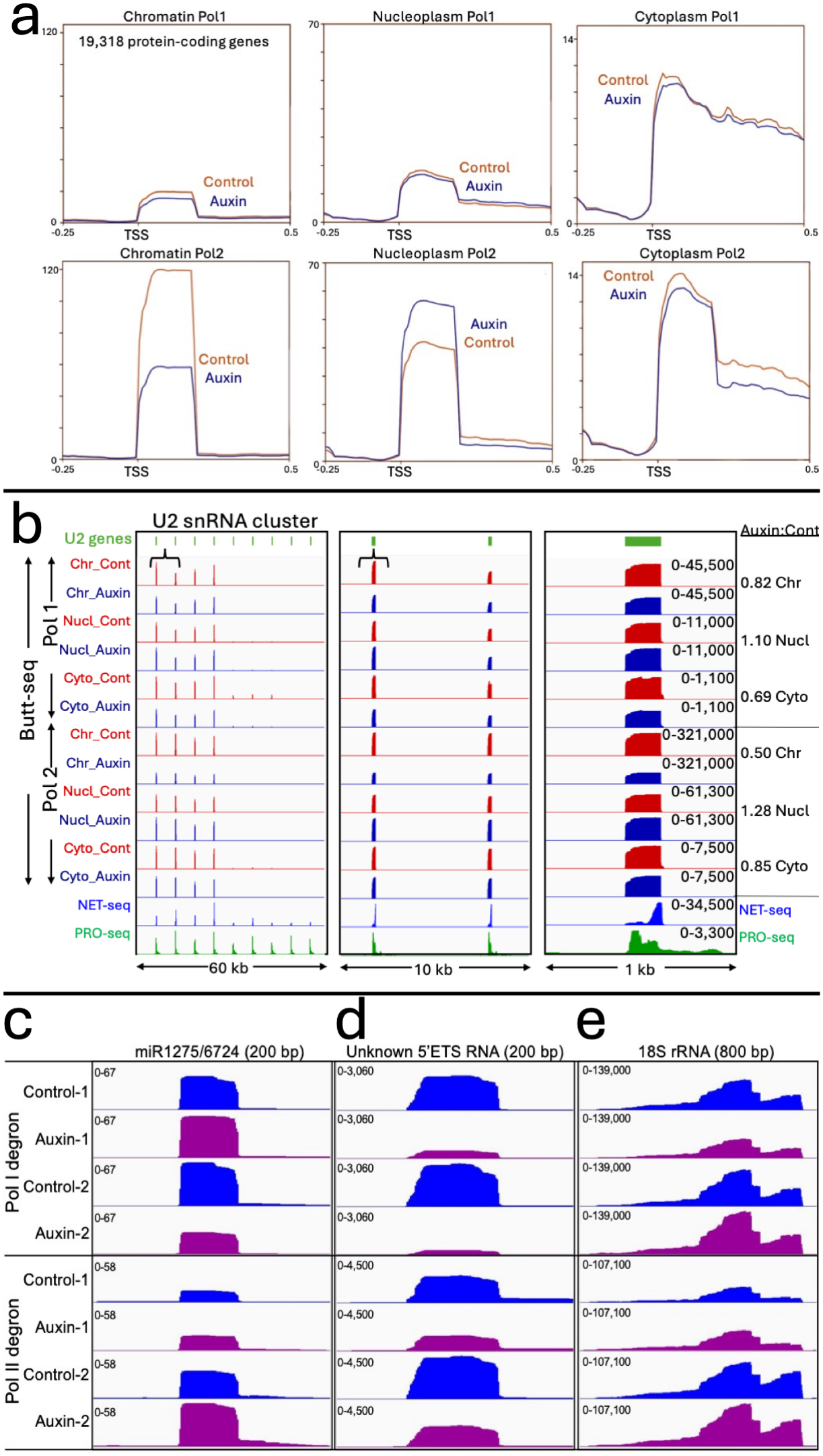
Down-regulation of S-phase-dependent histone genes with AID-mediated depletions of Pol1 and Pol2. **a)** Averaged profiles over TSSs and TESs comparing paired DMSO-treated and Auxin-treated Pol1-(top) and Pol2-degron cells for sub-cellular fractions. **b)** IGV browser tracks of the U2 snRNA cluster at chr17:44,110,044-44,170,042 of the hs1 (T2T-chm12 v.2 human genome assembly, showing expansions of the bracketed regions; **c-e)** IGV browser tracks of rDNA repeat regions showing replicate Butt-seq tracks at sites of **c)** the miR-1275/6724 microRNA precursor within the human rDNA spacer promoter, **d)** the ∼80-nt non-canonical foldback RNA in the 5’ ETS, and **e)** the 18S rRNA region, after DMSO (Control) or Auxin treatment.

To determine whether this sensitivity to AID-mediated depletion of Pol2 to protein-coding transcription is also observed for non-coding transcripts, we examined the human U2 snRNA cluster of 8 tandem genes on Chromosome 17. Consistent with the effects of AID-mediated depletion of Pol2 on protein-coding mRNAs, the U2 cluster showed a 50% overall reduction in the chromatin fraction, a 28% increase in the nucleoplasmic fraction, and a 15% decrease in the cytoplasmic fraction (**Fig. 4b**). AID-mediated depletion of Pol1 on the U2 cluster revealed changes in the same direction but weaker, where the 45-fold lower cytoplasmic signal relative to that of the chromatin fraction likely reflects the stability of these essential spliceosomal nuclear components.

Auxin-induced depletion of Pol1 revealed little net change in levels of miR1275/6724 with net increases for Pol2 depletion, which is consistent with both RNA Polymerases producing this 50-nt primary transcript (**Fig. 4c**). However, in light of the differences between replicates and the low level of miR1275/6724 relative to the levels of the ∼80-nt 5’ETS RNA (∼100-fold) and the 18S-derived transcripts (∼2,000-fold), we cannot exclude the possibility that sample-to-sample variation obscured the result (**Fig. S3**). In contrast, the effects of acute degradation were clearly evident for the ∼80-nt 5’ETS transcript, showing a 6-fold reduction after Pol1 depletion whereas Pol2 depletion reduced signal by half (**Fig. 4d**), with little effect of either depletion on 18S-derived nascent transcripts (**Fig. 4e**). These results suggest that 5’ETS nascent transcripts are Pol1-dependent, perhaps excised by a non-canonical small-RNA microprocessor from otherwise ordinary 47S nascent transcripts (26, 35). This possibility can account for the exceptional abundance of the ∼80-nt 5’ETS RNA in Butt-seq and NET-seq data and of a processed product in exosomes from multiple myeloma patient bone marrow (**Fig. 3d**).

### Butt-seq reveals a homeostatic mechanism for cell-cycle histone gene regulation

To determine whether the unexpected increase in nucleoplasmic Butt-seq signal over protein-coding genes with Pol2 depletion is a transcriptome-wide phenomenon, we plotted gene-by-gene changes in Butt-seq signal as the difference in normalized counts versus rank-ordered signal (Bland-Altman plots (32, 33)). Overall, we observed reductions for all fractions after Pol2 depletion (**Fig. 5a**). However, some of the most highly expressed genes were outliers in either direction for nucleoplasmic and cytoplasmic fractions (**Fig. S4a**), consistent with a previous observation that AID-mediated depletion of RPB1 results in both increases and decreases in gene expression (34). Among the most down-regulated genes with loss of RPB1 were the S-phase-dependent histone genes in that study, and indeed, we also observed pronounced reductions in histone RNA abundance from all three cellular subfractions for the clustered histone genes, with reductions proportional to level of expression (**Fig. 5b, S4b**). Unexpectedly, we also observed the same pronounced linearly expression-dependent reductions in S-phase-dependent histone gene transcript levels with AID-mediated depletion of Pol1, with relatively little effect on replication-independent variant histone mRNAs (**Fig. S4c**). This consistent downregulation with AID-mediated depletion of either Pol1 or Pol2 appears to be unique to the S-phase-dependent histone genes, as the RNAs encoding ribosomal protein genes showed weak inconsistent trends that differed between subfractions (**Fig. S4cd**).

**Figure 5:**
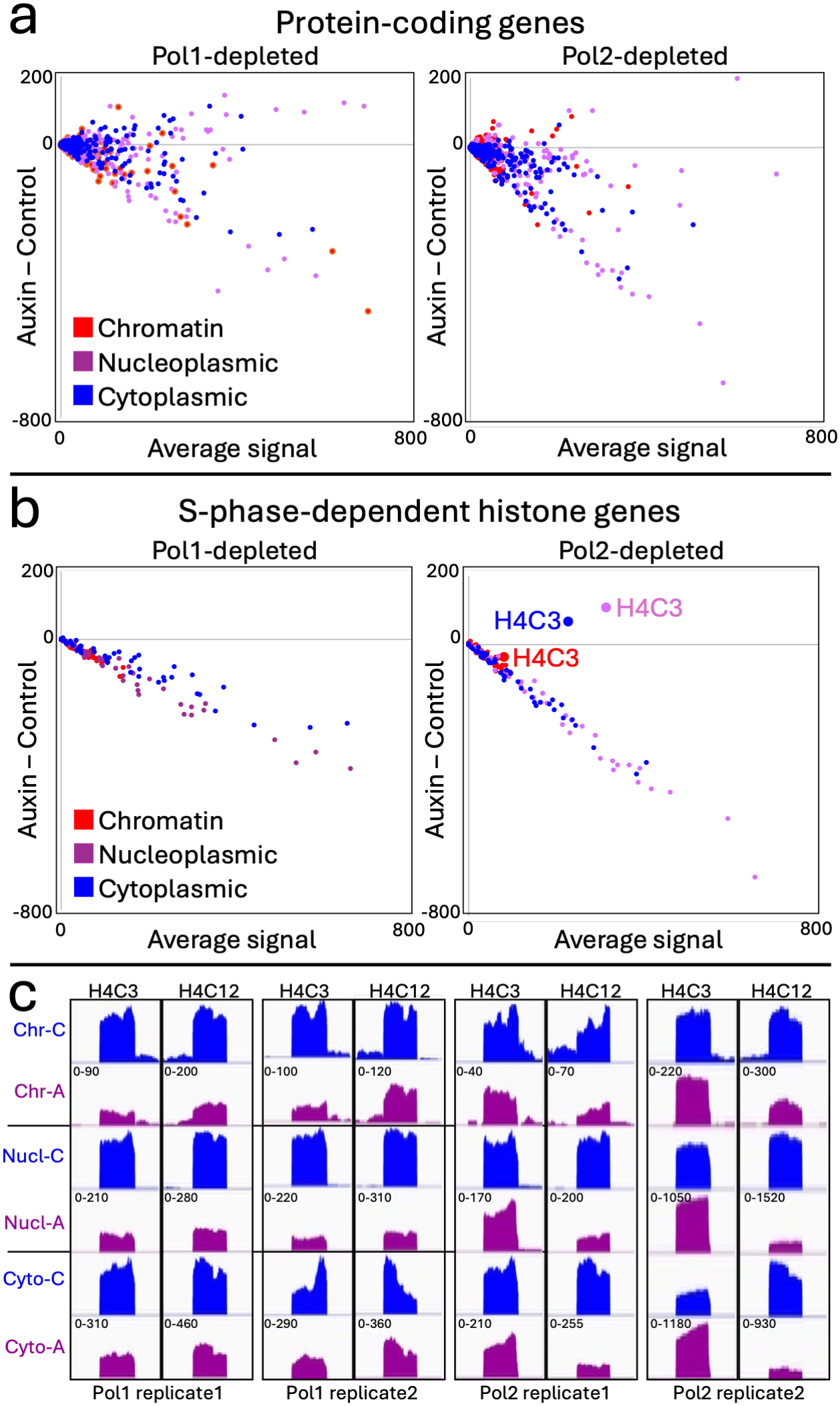
Down-regulation of S-phase-dependent histone genes with AID-mediated depletions of Pol1 and Pol2. Linear Bland-Altman plots showing normalized count differences between Auxin-treated HCT116 cells and paired DMSO-treated Control cells. Replicates were merged and downsampled to 12 million total reads. Chromatin, Nucleoplasmic and Cytoplasmic fractions are plotted together for Pol1 degron (left) and Pol2 degron (right); **a)** Protein-coding genes plotted on the same scale for all fractions; **b)** The 67 confirmed histone genes in the major Chromosome 6 and minor Chromosome 1 clusters from the NCBI Chr37 annotation, with H4C3 (red) and H4C12 (turquoise) circled; **c)** Tracks of H4C3 and H4C12 for two individual replicates for the Pol1 degron and two individual replicates from the Pol2 degron experiments for Control (C) and Auxin (A).

A striking exception to the downward trends in the Bland-Altman plots is the H4C3 gene, which increased in the nucleoplasmic and cytoplasmic fractions after Pol2 but not Pol1 depletion, whereas the 66 other histone genes in the major Chromosome 6 cluster and the minor Chromosome 1 cluster either decreased or were transcriptionally silent (**Fig. 5b**). H4C3 is otherwise unremarkable, showing moderately high expression in the Pol1 and Pol2 controls little different from H4C12 (**Fig. S5b**), both of which encode histone H4 and are within the Chromosome 6 histone gene cluster. The conspicuous increase in H4C3 Butt-seq signal in the nucleoplasmic and cytoplasmic fractions but not in the chromatin fraction is what would be expected for a negative regulator of histone gene transcription that is itself dependent on the dedicated histone mRNA processing machinery.

## Discussion

Here we have applied Butt-seq to cell lines and FFPEs, taking advantage of the efficient template switching and high processivity of TGIRT to make nascent transcript mapping competitive with standard mRNA-seq, which is designed for full exon coverage but is far from ideal for mapping other RNAs or for transcript counting. We showed that Butt-seq provides excellent nascent transcript mapping without gel purification, with better sensitivity for challenging foldback small Pol2 and Pol3 mouse brain FFPEs than is achieved using PRO-seq or NET-seq on fresh-frozen mouse embryonic stem cells. We also applied Butt-seq to RNA purified from subcellular fractions to infer export dynamics of small foldback RNAs from the ribosomal DNA genes. Indeed, our ability to sensitively resolve export of this abundant transcript in single untreated cell samples, which was undetectable in published TT-seq pulse-chase data from multiple time points (14), introduces a new general strategy for following RNA dynamics. An additional advantage of Butt-seq is its sensitivity to AID-mediated depletion of RNA Polymerases (36), which can help understand the transcriptional dynamics of mRNAs and both small and long non-coding RNAs. Thus, our simplified Butt-seq protocol provides a unique whole-transcriptome mapping tool that represents a major upgrade for general RNA sequencing applications. Further improvements to the Butt-seq protocol, such as performing fractionations on Concanavalin-coated magnetic beads as is done for CUT&RUN (17) and CUT&Tag (18), will make Butt-seq compatible with other modalities, such as KAS-CUT&Tag, which adds a structural dimension to RNA Polymerase profiling by mapping transcription bubbles (22).

This study was motivated by questions raised by our previous discovery of an abundant conserved microRNA precursor produced by the human rDNA spacer promoter (26). Foremost among these was whether the unique miR-1275/6724 microRNA precursor transcript, which is processed into by non-canonical machineries and is conserved in primates, has a unique function. MicroRNAs are functional when their abundance is sufficiently high to target mRNAs for degradation and silencing (37). Based on the apparent absence of miR-1275/6728 from both chromatin and nucleoplasmic fractions after a pulse-chase using TT-seq (14), we had proposed that this superabundant microRNA precursor has conserved extracellular functions, accounting for the exceptionally high levels of both miR-1275 and miR-6724 in circulation. Here we have used Butt-seq profiling of subnuclear fractions to show that the primary transcript is not entirely depleted from the nucleoplasm and cytoplasm relative to the chromatin-bound fraction, and its complete absence from exosomes implies that it is efficiently exported into the extracellular space (38). There it remains stable enough for both miR-1275 and miR-6724 to be detected as among the most abundant of all annotated microRNAs in plasma and/or urine (39–41). As microRNAs target mRNAs for degradation and silencing by hybridization over only a 6-8 nucleotide stretch of the targeted sequence, any microRNA may have hundreds of mRNA targets in a cell. Work from *C. elegans* shows that functional targets include transcription factors, which are relatively vulnerable to targeting by abundant microRNAs owing to their low concentrations in cells (42). We speculate that cancer cells take advantage of microRNA target promiscuity to condition the local tumor microenvironment, for example in the arms race with host adaptive immunity cells.

A second question raised by our discovery of the miR1275/6724 precursor abundantly transcribed in human and primate spacer promoters (26) was the precise role of CTCF, which we showed binds immediately upstream of the TBP-, Mediator-, DSIF- and NELF-bound spacer promoter and immediately downstream of the 50-bp transcribed region (26). Our analysis of acute CTCF depletion data had shown down-regulation of the spacer promoter with only minor reduction in 47S rRNA transcription. Based on these findings and the observation of cohesion at spacer promoters (43), we proposed a model in which the upstream and downstream CTCF sites dimerize in parallel to form a 400-bp loop. This small CTCF-mediated loop would insulate the miR-1275/6724 transcription unit and so protect the 47S rRNA promoter from readthrough transcription (26). A recent report provides support for our model by showing that parallel dimerization of CTCF sites is observed *in vitro* and dimer disruption interferes with loop formation (44). Our new evidence that AID-mediated depletions of Pol1 and Pol2 affect spacer promoter transcription independently of 5’ETS transcription argues for a more general architectural role for CTCF than insulation of Pol2 transcription to maintain TAD boundaries. Considering the conservation of CTCF at spacer promoters in mammals (43, 45), we propose that high-affinity CTCF binding and dimerization have evolved for insulating mammalian spacer promoters. This would imply that CTCF’s unique features acquired for spacer promoter insulation have optimized it for “moonlighting” (46) at mammalian Pol2 genes for boundary functions. CTCF moonlighting at Pol2 genes is consistent with the observation that Drosophila CTCF requires CP190 for full boundary function (47), and that human CTCF boundary function is not essential for regulating the genes that it insulates (48).

Our findings may also help explain previous evidence for non-nucleolar Pol1 (36), in that we observed that S-phase-dependent histone gene transcription is proportionally reduced upon depletion of both Pol1 and Pol2. The S-phase-dependent histone genes are sequestered within a phase-separated nuclear body, the Histone Locus Body (HLB) (49). Primary transcripts are processed in the HLB by dedicated factors, which are unlike all other protein-coding mRNAs in that they are not polyadenylated, but rather use 3’-end processing factors that are dedicated to histone mRNA 3’-end formation. The 5’ ends of histone mRNAs are capped by 7-methylguanosine co-transcriptionally by Pol2, whereas Pol1 transcripts are uncapped, which makes it unlikely that any Pol1-generated histone mRNAs are involved in this fundamental homeostatic regulatory relationship, although mechanistic detail is missing. However, we have previously proposed that global upregulation of all three RNA Polymerases and associated up-regulation of the S-phase-dependent histone genes drive pluripotency in stem cells and in MYC-driven malignancies to maintain a stoichiometric balance between ribosomal RNA and mRNA abundances (33, 50). As cell growth and proliferation are coupled, AID-mediated depletion of Pol1 may indirectly inhibit histone gene transcription to maintain this balance. Thus, our finding that depletion of either Pol1 or Pol2 specifically reduces S-phase-dependent histone gene transcription in a linear expression-dependent manner provides experimental support for this fundamental homeostatic mechanism.

We have previously shown that histone H4 is a negative feedback regulator of the S-phase-dependent histone genes in Drosophila testes when cells exit the cell cycle, and in human cells H4 binds directly to the NPAT transcription factor, which recruits Pol2 (51, 52). At the G1/S-phase restriction point, NPAT phosphorylated by Cyclin E/CDK2 and H4 is symmetrically dimethylated on Arginine-3 by PRMT5 to activate histone gene transcription (52). These observations left open the question of which H4 genes are responsible and whether the regulation is at the transcriptional, co- or post-transcriptional level. Our finding that the H4C3 gene is exceptional in showing upregulation in nucleoplasmic and cytoplasmic Butt-seq fractions with depletion of Pol2, when all other active genes in the major Chromosome 6 and minor Chromosome 1 clusters are down-regulated, identifies it as a candidate master regulator of histone gene transcription.

Tessadori–Bicknell-van Haaften syndrome patients who carry an H4K91 gain-of-function mutation in a single allele of their H4C3 gene show down-regulation of 25 genes encoding all five histone classes over almost the entire ∼1.9-Mb major histone cluster on Chromosome 6 in fibroblasts, despite the mutant protein accounting for only ∼1-2% of nucleosomes (53). Expression of the human H4C3 gene in zebrafish embryos recapitulated the human neurodevelopmental defects and caused genomic instability, resulting in increased apoptosis and cell cycle progression anomalies during early development. These observations provide genetic and *in vivo* evidence that a single heterozygous copy of the non-nucleosomal H4C3 gene suffices to silence the histone genes over the vertebrate cell cycle. The ability of Butt-seq fractionation to reveal this fundamental insight into conserved histone and cell cycle biology and illuminate the mechanism underlying a human disease illustrates the value of profiling full transcriptome dynamics.

## Materials and Methods

### Cell culture

K562 cells were maintained in IMDM (Gibco, 12440053) supplemented with 10% heat-inactivated FBS, seeded at 0.1 × 10⁶ cells/mL, and grown for two days in a humidified incubator at 37 °C with 5% CO₂ before harvesting.

HCT116-POLR2A-AID215, HCT116-POLR1A-AID17, and HCT116 cells were grown in McCoy’s 5A Modified Medium (#16600-082, Thermo Fisher Scientific) supplemented with 10% FBS (#16000-044, Thermo Fisher Scientific) and penicillin-streptomycin (100 μg/ml; #15140-122, Thermo Fisher Scientific) as described (36). All cells were cultured under recommended conditions at 37°C and 5% CO_2_. Lines in this study were maintained between passage 5 and 20. Cells were allowed at least 48 hours to re-adhere and recover from trypsin-induced detachment prior to perturbation experiments.

### Auxin treatment for RNA Polymerase depletions

Perturbation experiments were performed at a confluence between 40–70%. HCT116-POLR1A-AID cells or HCT116-POLR2A-AID2 were plated and grown to a confluence between 40–70% prior to treatment. To induce expression of OsTIR1 in HCT116-POLR1A-AID, 1 μg/ml of doxycycline (Fisher Scientific, #10592-13-9) was added to cells 24 hours prior to auxin treatment. HCT116-POLR1A-AID cells were treated with 500 μM Indole-3-acetic acid sodium salt (IAA, Sigma Aldrich, #6505-45-9) to degrade endogenous POLR1A. HCT116-POLR2A-AID2 cells were treated with 1 µM 5-phenyl-indole-3-acetic acid (5-Ph-IAA; MedChemExpress HY-134653) to degrade endogenous POLR2A. HCT116 Control cells were treated with DMSO (#J66650.AE, Thermo Scientific). Treatments were for 6 hours.

### Subcellular fractionation and RNA isolation

Each sample extraction started with 500,000 cells. Frozen cells were thawed on ice, diluted to 10 mL with ice-cold 1× DPBS, pelleted (600 × g, 5 min), and the supernatant removed. Fresh cells were pelleted directly from growth medium, washed once with Dulbecco’s Phosphate Buffered Saline (Sigma 59331C), and pelleted again with the supernatant removed. Cells were resuspended in 500 µL cell lysis buffer (10 mM Tris-HCl pH 7.5, 2 mM MgCl₂, 10 mM KCl, 0.6 mM spermidine, 0.2 mM spermine, 3 mM TCEP, 0.03% Tween-20, 0.1% BSA, 1 U/µL SUPERase•In, 1× cOmplete protease inhibitor) and lysed on ice for 15 min, with gentle vortexing (setting 4, three 2-second pulses) at approximately 5-minute intervals. Lysates were passed through a 20-µm mesh filter (PluriSelect), and nuclei were pelleted (600 × g, 5 min, 4°C); the filtrate removed at this stage was retained as the cytoplasmic fraction (CytoF) and combined with 3 volumes of TRIzol reagent (Invitrogen). Pelleted nuclei were resuspended in 100 uL nuclear lysis buffer (10 mM HEPES-NaOH pH 7.5, 100 mM KCl, 0.1 mM EDTA, 10% glycerol, 0.15 mM spermine, 0.5 mM spermidine, 0.1 mM NaF, 0.1 mM Na₃VO₄, 0.1 mM ZnCl₂, 1 mM TCEP, 1 U/µL SUPERase•In, 1× cOmplete protease inhibitor).

Chromatin was precipitated from the nuclear lysate by addition of an equal volume of NUN buffer (25 mM HEPES-NaOH, pH 7.5, 300 mM NaCl, 1 M urea, 1% NP-40, 1 mM TCEP, 3% Empigen, 1 U/µL SUPERase•In, 1× cOmplete protease inhibitor) with constant agitation on a vortexer fitted with a foam tube adapter (level 4.5, 10 min, 4°C). The insoluble chromatin pellet (ChF) was collected by centrifugation (21,000 × g, 10 min, 4°C); the supernatant was retained as the soluble nuclear fraction and combined with 3 volumes of TRIzol.

RNA was extracted from the chromatin pellet, the nucleoplasmic fraction (NucF), and the cytoplasmic fraction (CytoF) using TRIzol, beginning with a 40-minute incubation at room temperature, then incubation at 55°C for 10 min — with occasional, thorough vortexing of the ChF fraction to ensure complete dissolution of the pellet — followed by chloroform:isoamyl alcohol (49:1) phase separation in Phase Lock Gel tubes, isopropanol precipitation with glycogen carrier, two washes in 75% ethanol, and TURBO DNase treatment (Invitrogen; 37°C, 30 min) to remove genomic DNA. DNase was removed by phenol:chloroform:isoamyl alcohol extraction and a second isopropanol precipitation; RNA was resuspended in nuclease-free water containing SUPERase•In. RNA quality and concentration were assessed by Nanodrop and Agilent TapeStation.

Nascent RNA was also prepared from formalin-fixed, paraffin-embedded (FFPE) mouse tissue sections (10 µm) (25). Slides were deparaffinized by sequential immersion in Safe Clear II (10 min, room temperature), 100% ethanol (3–5 min), 50% ethanol (3–5 min), and 10% ethanol (3–5 min). Cross-links were reversed by incubating slides in cross-link reversal buffer (approximately 0.8 M Tris-HCl pH 8.0, 0.2 mM EDTA (25)) at 85°C for 1.5 h, followed by a brief rinse in 10 mM HEPES-NaOH (pH 7.5). Tissue was lysed by wicking excess liquid from the slide and pipetting approximately 50 µL of nuclear lysis buffer directly over the tissue. Tissue was scraped from slides with a clean razor blade into a 1.5 mL pestle-fitting tube, and the slides were rinsed with additional lysis buffer to bring the total volume to 100 µL. Tissue was homogenized with a pestle and held at 4°C overnight. The resulting lysate was carried forward into the chromatin isolation and RNA extraction procedure described above, beginning at the NUN extraction step.

### Butt-seq library preparation

We followed the Butt-seq protocol described by Yu and Rosbash [13], except as noted below. Purified RNA was concentrated over paramagnetic RNA-binding beads (MagBio HighPrep RNA Elite Beads, RC90005), washed in 80% ethanol, and eluted in nuclease-free water containing SUPERase•In, at a concentration calculated to deliver the target RNA input within a 2 µL volume.

The first-strand adapter (SCR2R) and second-strand adapter (meR1R) were each prepared freshly each day by annealing the RNA oligo with its corresponding DNA oligo in 1× annealing buffer (10 mM Tris-HCl pH 7.5, 10 mM EDTA, 10 mM TCEP pH 7.5), heating to 88°C for 2 min followed by a 0.1°C/s ramp down to 10°C. In place of the random 8-nucleotide unique molecular identifier (UMI) specified in the original Butt-seq adapter design, the first-strand adapter (SCR2R) was synthesized as four separate DNA oligo variants, each carrying one of four fixed 8-bp index sequences corresponding to the standard Illumina Nextera indices (54). All four SCR2R variants were pooled and used together in every first-strand reaction, so each library carries all four indices rather than a single unique one; this was accounted for at the demultiplexing stage, with sample names appended with the corresponding suffix (Ad2.1–2.4). Separate, sample-specific indices were introduced independently via the PCR primer during amplification.

First-strand cDNA synthesis and 3′-adapter incorporation were performed simultaneously using Induro Reverse Transcriptase (NEB, M0681L). A 10× ButtRT buffer (100 mM HEPES pH 7.9, 500 mM NaCl, 50 mM MgCl₂, 10 mM TCEP) was prepared and heated to 65°C for 10 min to inactivate residual RNases (a step enabled by the presence of TCEP). A master mix of 1× ButtRT buffer, annealed SCR2R adapter, Induro RT, 50% PEG-3350, and RNA input (30 or 116 ng for cell-based samples, ∼144 ng for FFPE samples) was combined and incubated on ice for 30 min. The reaction was then initiated by addition of a concentrated NaCl/dNTP mix (prepared at a 30:1 ratio of 2 M NaCl to 5 mM dNTPs in the standard reaction) and incubated at 25°C for 1 min, ramped to 60°C at 0.5°C/s, held at 60°C for 5 s, then cooled to 4°C — deliberately limiting cDNA extension length. Reactions were treated with an Exonuclease III master mix (NEBuffer 1, Exonuclease III [NEB, M0206L], and water) and incubated at 37°C for 8 min to partially digest unincorporated adapter. Induro RT was released from the cDNA and residual RNA hydrolyzed by addition of 1 N NaOH and incubation at 95°C for 5 min, followed by neutralization with 1 N HCl. Single-stranded cDNA was purified using a combined ethanol/paramagnetic bead method (24 uL of each 95% ethanol and MagBio HighPrep beads added directly to the reaction), with two washes in 80% ethanol and elution in a small volume of nuclease-free water.

Second-strand synthesis used Induro RT and pre-annealed meR1R adapter under the same ButtRT buffer/PEG-3350 conditions, incubated on ice for 30 min, then initiated by addition of a concentrated NaCl/dNTP mix (prepared at a 20:1 ratio of 2 M NaCl to 20 mM dNTPs) and incubated at 25°C for 1 min, ramped to 60°C at 0.5°C/s, and held at 60°C for 1 min — a higher dNTP concentration and longer incubation than the first-strand reaction, since limiting product length is no longer necessary at this stage. Induro RT was released by addition of 0.2% SDS and incubation at 55°C for 5 min, and double-stranded cDNA was purified by paramagnetic bead cleanup (MagBio HighPrep beads, 2.27× volume).

Libraries were PCR-amplified using NEBNext Ultra II Q5 Master Mix (NEB, M0544L) with a universal primer (SCP7) and a sample-specific indexed primer, using the following thermal profile: 72°C for 2 min (to fill in the single-stranded meR1R adapter), 98°C for 2 min (initial denaturation), then cycling between 98°C for 10 s and 65°C for 10 s, followed by a final extension at 72°C for 1 min. The standard cycle number was 11; a subset of reactions (below) was also run at 9 cycles. PCR products were purified by paramagnetic bead cleanup (MagBio HighPrep beads, 1.3× volume) and eluted in nuclease-free water.

### Adapter-dimer reduction: variations tested

To identify a way to reduce adapter-dimer formation and determine whether gel extraction of the libraries could be eliminated from the standard Butt-seq workflow, we tested several modifications to the first-strand reaction and adapter concentrations, all using the same K562 nuclear fraction (NucF) RNA and all purified by bead cleanup alone, without gel extraction (Fig. 1a–b). We first asked whether simply increasing adapter concentration would outcompete dimer formation. Using 116 ng of RNA input, the standard first-strand program (25°C for 1 min, ramp to 60°C, 5 s hold), and 11 cycles of PCR, we 1) raised the concentration of the first-strand adapter (**Fig. 1b-c**, 6X Scr2r), 2) the second-strand adapter (**Fig. 1b-c**, 6X Mer1), or 3) both (**Fig. 1b-c**, 6X Both), to approximately 6-fold their standard levels. We next asked whether increasing dNTPs or time in the first strand synthesis would improve outcome. Using 30 ng of RNA input, we ran four variations side by side: 4) the unmodified standard reaction (**Fig. 1b-c**, Standard); 5) a combined condition with both the dNTP concentration raised to approximately the second-strand level and the 60°C incubation extended from 5 seconds to 1 minute (Fig. **1b-c**, <PCR); 6) the increased dNTP concentration on its own, with incubation time left standard (**Fig. 1b-c**, >dNTPs); and 7) the extended incubation time on its own, with dNTP concentration left standard (**Fig. 1b-c**, >time).

For this series, final libraries were purified solely by paramagnetic bead cleanup following PCR amplification; the agarose gel size-selection/extraction step used in the standard protocol was omitted for libraries in this series. Libraries representing the following conditions were sequenced: all 6-fold increased adapters (each at the standard PCR cycle number); and the standard, increased-dNTP, increased-incubation-time, and combined (increased-dNTP-plus-time) first-strand conditions (each PCR-amplified at either cycle number, 9 or 11). Samples were pooled by molarity, including a Gel-purified sample (**Fig. 1b-c**, w/Gel) and sequenced via Nova-seq platform for single-end 100-nt reads and FFPE samples for paired-end 50-bp reads.

### Data Processing

Paired-end 50-bp reads were trimmed using cutadapt 4.4 with parameters “--nextseq-trim 20 -m 20 -a AGATCGGAAGAGCACACGTCTGAACTCCAGTCA -A AGATCGGAAGAGCGTCGTGTAGGGAAAGAGTGT” and then aligned to hg19 from UCSC using bowtie2 2.5.1 with parameters “--very-sensitive-local --soft-clipped-unmapped-tlen --no-unal --no-mixed --no-discordant --dovetail --phred33 -I 10 -X 1000”. Properly paired reads were extracted from the alignments into a bed file using bedtools 2.30 “bamtobe”d with parameters “-bedpe -mate1”.

For 100-bp single-end reads were trimmed using cutadapt 4.4 with parameters “-q 20 -m 20 -O 10 --nextseq-trim 20 --poly-a -a AGATCGGAAGAGC -a nextera=CTGTCTCTTATA -a polyT=T{20} -a polyG=G{20}” and then aligned to hg19 from UCSC using bowtie2 2.5.1 with paramters “--very-sensitive-local --soft-clipped-unmapped-tlen --phred33”. Properly paired reads were extracted from the alignments into a bed file using bedtools 2.30 “bamtobed”.

For each data type, mapped fragments for all replicates were combined and then 12 million fragments were randomly selected for each. Tracks were computed for each 12 million fragment subset as fraction-normalized counts using bedtools 2.30 “genomecov”. This track is computed as the fraction of counts at each base pair scaled by the size of the hg19 reference sequence so that if the counts were uniformly distributed across the reference sequence there would be one at each position. For Figure 3, reads were mapped to chm13_mini as described (26).

The set of 19,318 protein-coding genes were obtained from https://ftp.ncbi.nlm.nih.gov/refseq/H_sapiens/annotation/GRCh37_latest/refseq_identifiers/GRCh37_latest_genomic.gff.gz (2022-03-12). For each gene, two 750-bp regions were computed, one around each end (TSS and TES), for 250-bp outside and 500-bp inside the gene. The fraction-normalized count track values within these regions were used for subsequent analyses.

Heatmaps were computed using deepTools 3.5.4 “computeMatrix” with TSS parameters “reference-point -q -S $bw -R $bed -b 250 -a 500 --referencePoint TSS --binSize 10 --averageTypeBins mean” and TSE parameters “reference-point -q -S $bw -R $bed -b 500 -a 250 --referencePoint TES --binSize 10 --averageTypeBins mean”.

Bland-Altman plots were computed as x=(T+N)/2 and y=(T-N) between type (T) and corresponding control (N). The values used for T and N were the sum/average of the fraction-normalized track values within the 750-bp gene regions using bedtools 2.30 “intersect”.

Alignment and fraction-normalized count scripts are available at: https://doi.org/10.5281/zenodo.20571836.

## Author contributions

T.B. L.M.C., L.A. and S.H. designed the research; T.D.B., L.M.C., K.A., C.A.C., and S.H. performed the research; J.G.H. and S.H. analyzed the data; S.H. wrote the paper.

## Acknowledgments

We thank Yiling Xu and Tiffany Kuo for technical assistance, Alex Zevin, Matthew Fitzgibbon and the Fred Hutch Genomics and Bioinformatics Shared Resource for sequencing and bioinformatics support, and Howard Hughes Medical Institute for funding.

---

**Table S1:** Calculation of cell numbers per sample.

| **Human samples (HCT116 or K562)** | **Fraction** | **Treatment** | **Fraction RNA used** | **# Cells** | **# Cells/Expt** |  |
|---|---|---|---|---|---|---|
| 3b_POLR2A_Auxin_ChF_rep2 | Chromatin | Auxin | 0.1468 | 500000 | 73413 |  |
| 5a_POLR1A_Auxin_ChF_rep 1 | Chromatin | Auxin | 0.0924 | 500000 | 46200 |  |
| 5c_POLR1A_Auxin_ChF_rep 2 | Chromatin | Auxin | 0.0920 | 500000 | 46003 |  |
| 2b_POLR2A_Control_ChF_rep2 | Chromatin | Control | 0.1597 | 500000 | 79867 |  |
| 4a_POLR1A_Control_ChF_rep 1 | Chromatin | Control | 0.1450 | 500000 | 72485 |  |
| 4c_POLR1A_Control_ChF_rep 2 | Chromatin | Control | 0.1014 | 500000 | 50680 |  |
| 1b_POLR2A_DMSO_ChF_rep2 | Chromatin | DMSO | 0.0850 | 500000 | 42502 |  |
| 3b_POLR2A_Auxin_CytoF_rep2 | Cytoplasm | Auxin | 0.1951 | 500000 | 97568 |  |
| 5a_POLR1A_Auxin_CytoF_rep 1 | Cytoplasm | Auxin | 0.0747 | 500000 | 37333 |  |
| 5c_POLR1A_Auxin_CytoF_rep 2 | Cytoplasm | Auxin | 0.0813 | 500000 | 40629 |  |
| 2b_POLR2A_Control_CytoF_rep2 | Cytoplasm | Control | 0.0872 | 500000 | 43582 |  |
| 4a_POLR1A_Control_CytoF_rep 1 | Cytoplasm | Control | 0.0781 | 500000 | 39034 |  |
| 4c_POLR1A_Control_CytoF_rep 2 | Cytoplasm | Control | 0.0651 | 500000 | 32551 |  |
| 1b_POLR2A_DMSO_CytoF_rep2 | Cytoplasm | DMSO | 0.0721 | 500000 | 36047 |  |
| 3b_POLR2A_Auxin_NucF_rep2 | Nucleoplasm | Auxin | 0.0127 | 500000 | 6355 |  |
| 5a_POLR1A_Auxin_NucF_rep 1 | Nucleoplasm | Auxin | 0.0131 | 500000 | 6557 |  |
| 5c_POLR1A_Auxin_NucF_rep 2 | Nucleoplasm | Auxin | 0.0165 | 500000 | 8267 |  |
| 2b_POLR2A_Control_NucF_rep2 | Nucleoplasm | Control | 0.0103 | 500000 | 5130 |  |
| 4a_POLR1A_Control_NucF_rep 1 | Nucleoplasm | Control | 0.0139 | 500000 | 6958 |  |
| 4c_POLR1A_Control_NucF_rep 2 | Nucleoplasm | Control | 0.0137 | 500000 | 6865 |  |
| 1b_POLR2A_DMSO_NucF_rep2 | Nucleoplasm | DMSO | 0.0120 | 500000 | 5997 |  |
| TB_Hs_K562NucF_10XScr2_noGE | Nucleoplasm | None | 0.0167 | 500000 | 8351 |  |
| TB_Hs_K562NucF_10XMer1_noGE | Nucleoplasm | None | 0.0167 | 500000 | 8351 |  |
| TB_Hs_K562NucF_10XBoth_noGE | Nucleoplasm | None | 0.0167 | 500000 | 8351 |  |
| TB_Hs_K562NucF_1.11pcr_noGE | Nucleoplasm | None | 0.0043 | 500000 | 2160 |  |
| TB_Hs_K562NucF_2.9pcr_noGE | Nucleoplasm | None | 0.0043 | 500000 | 2160 |  |
| TB_Hs_K562NucF_3.11pcr_noGE | Nucleoplasm | None | 0.0043 | 500000 | 2160 |  |
| TB_Hs_K562NucF_4.11pcr_noGE | Nucleoplasm | None | 0.0043 | 500000 | 2160 |  |
| **Mouse 10 micron brain tumors** |  |  |  |  |  |  |
| **Complete Sample Name** | **Fraction** | **Treatment** | **Fraction** | **# Cells** | **#Cells/Expt** | **%Tumor** |
| TB_Mm_FFPE_YAP1 32509_20260819 | FFPE | None | 0.1800 | 453,000 | 81540 | 31% |
| TB_Mm_FFPE_PDGFB 32509_20260819 | FFPE | None | 0.1800 | 697000 | 125460 | 38% |
| TB_Mm_RELA 33005_20260819 | FFPE | None | 0.1800 | 1780000 | 320400 | 85% |

**Figure S1:**
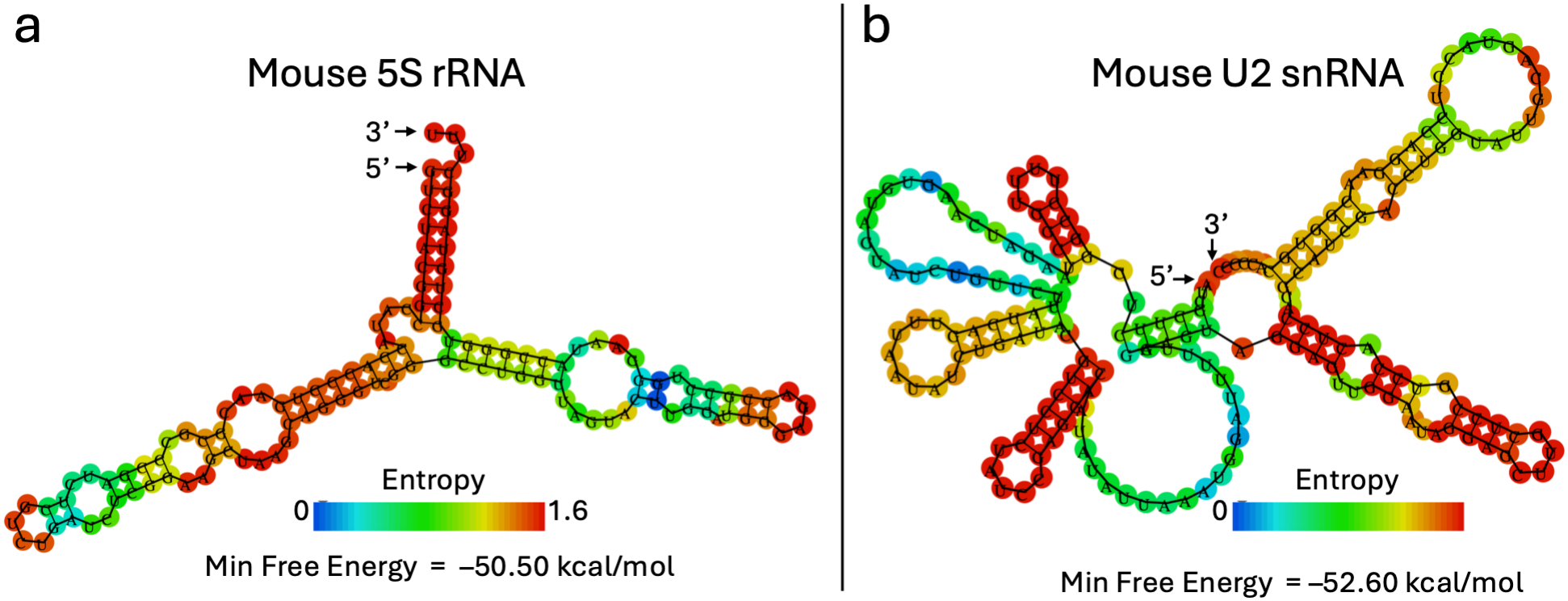
Foldback structures of small housekeeping RNAs. **a)** Mouse 5S rRNA (121 nt); **b)** Mouse U2 snRNA (190 nt).

**Figure S2:**
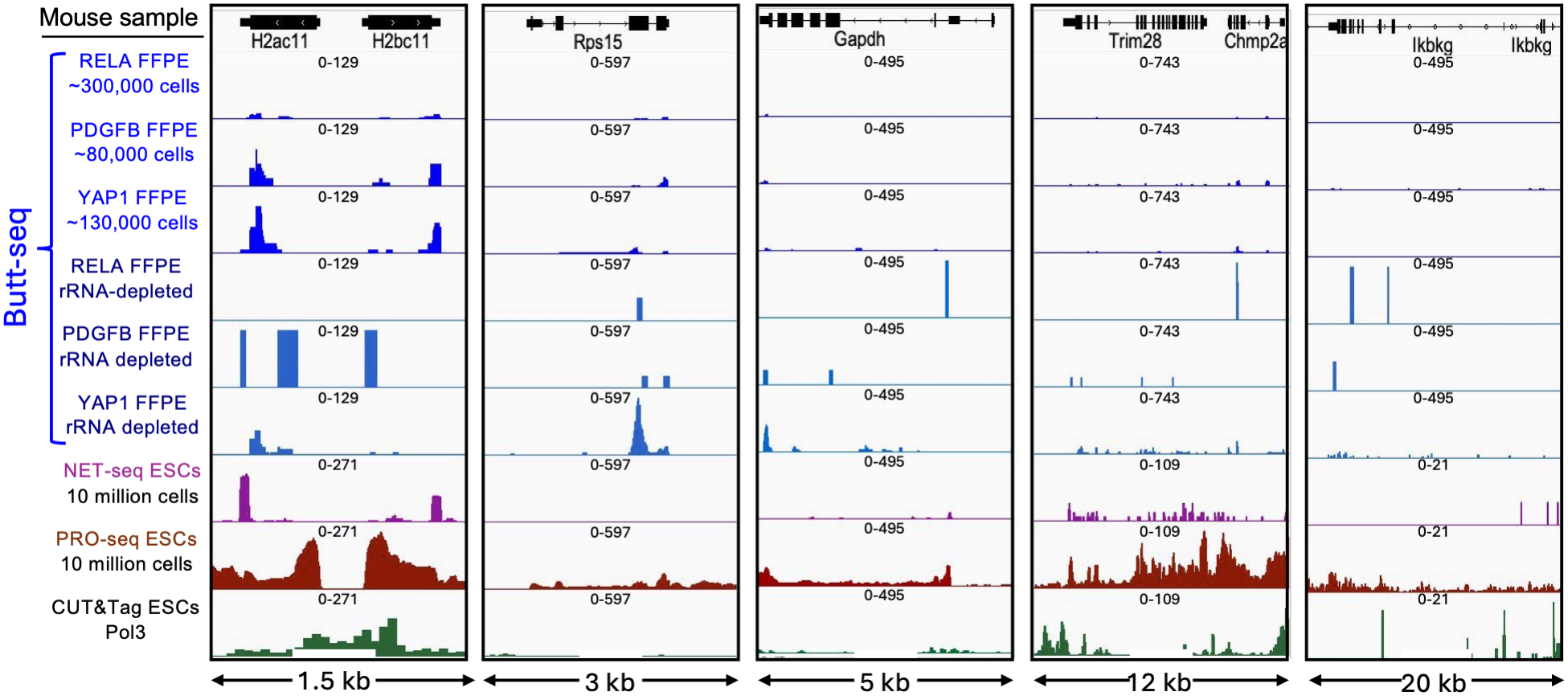
FFPE-Butt-seq for protein-coding genes. Mouse orthologs of representative housekeeping gene tracks shown in Figure 1c, except for FFPE Butt-seq, comparing treatments to one another and to NET-seq, PRO-seq and Pol3 CUT&Tag profiles as in Figure 2b.

**Figure S3:**
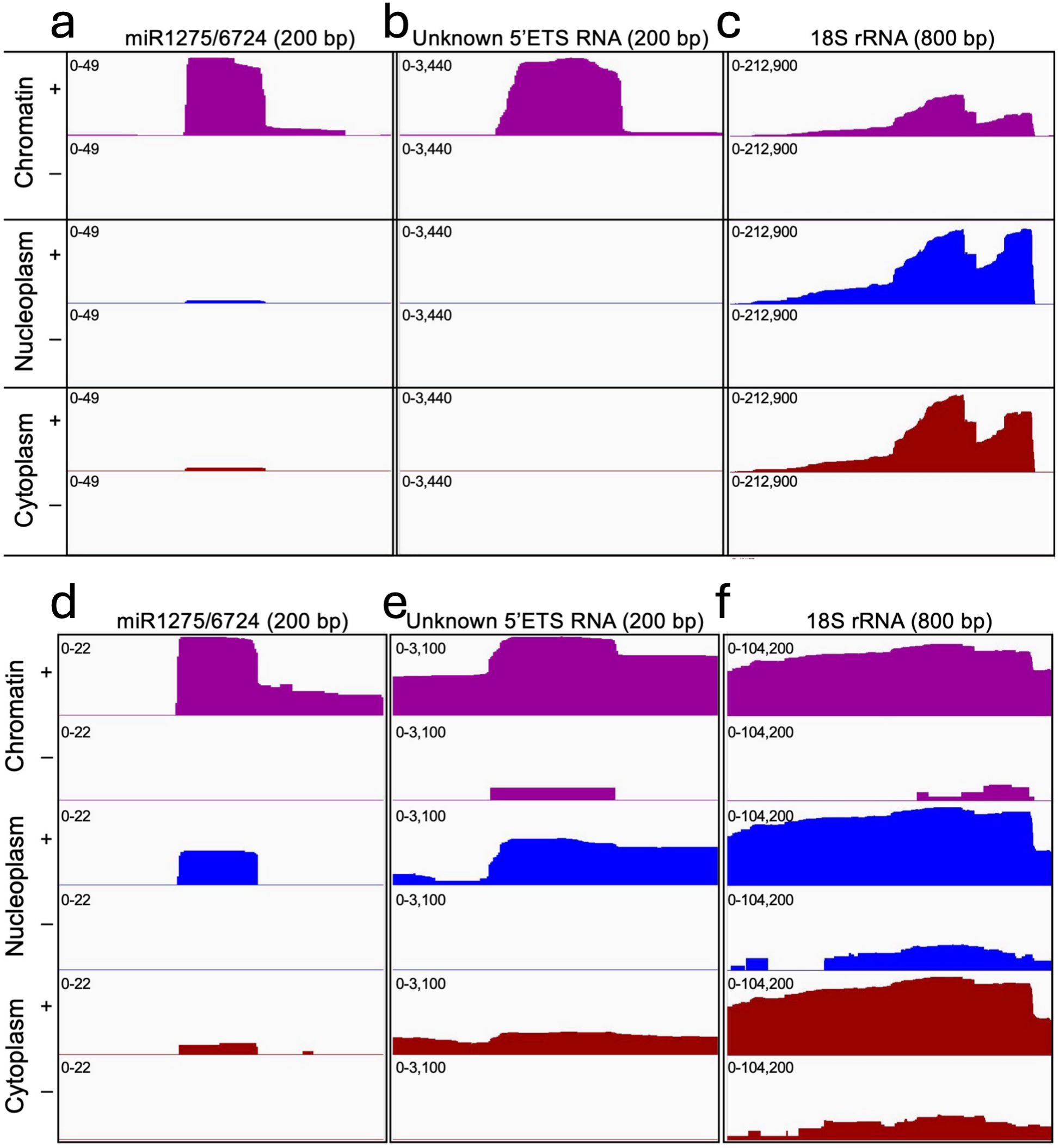
Butt-seq of subcellular fractions detects export of small RNAs from rDNA arrays in HCT116 cells. See the legend to Figure 3a-c.

**Figure S4:**
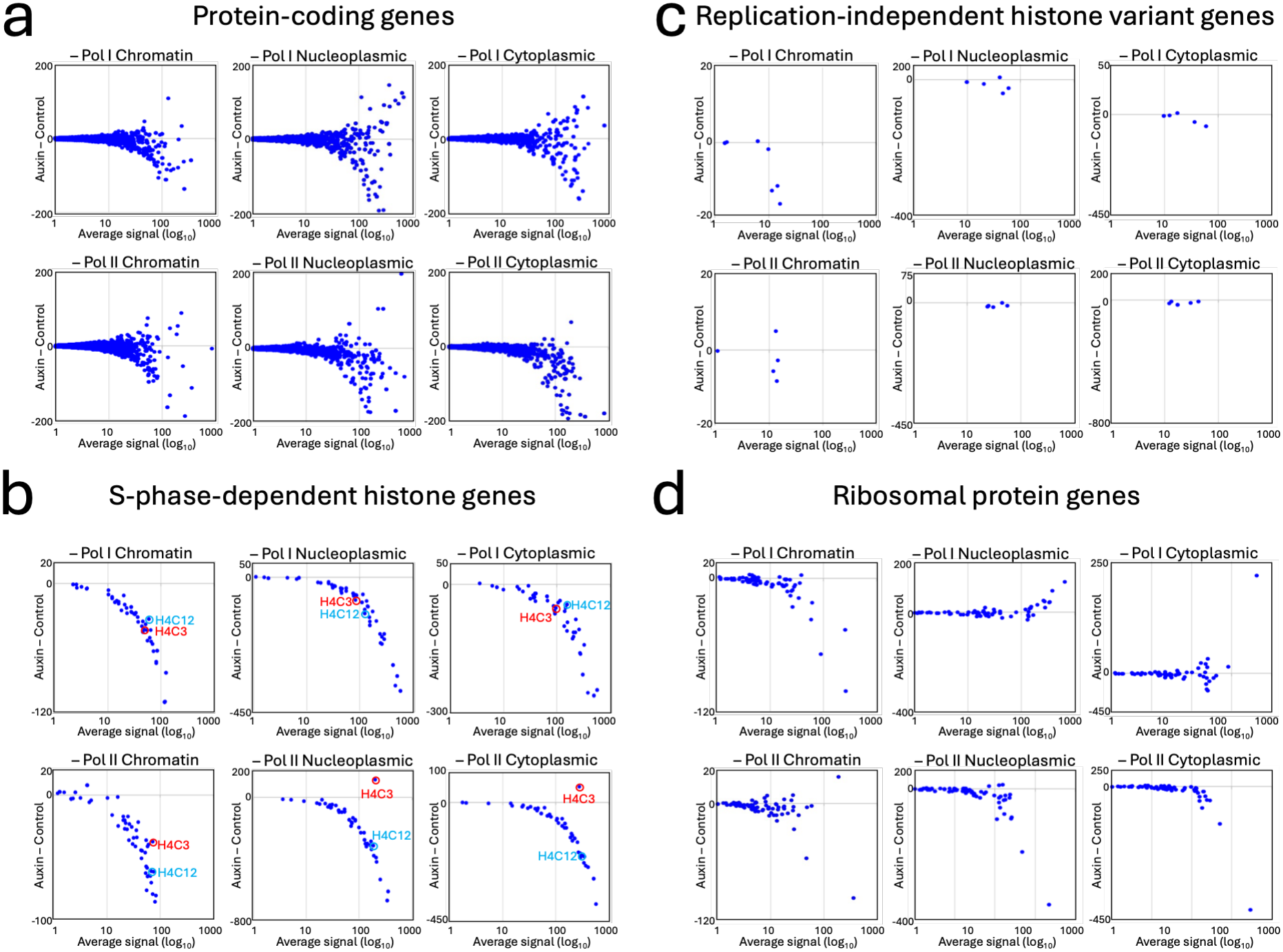
Mixed effects Pol1 and Pol2 depletions at variant histone and ribosomal protein genes. Modified Bland-Altman plots showing normalized count differences between Auxin-treated HCT116 cells and paired DMSO-treated Control cells on the *y*-axis and the average on the log-scaled *x*-axis to show the full signal range. Replicates were merged and downsampled to 12 million total reads. Left to right: Chromatin, Nucleoplasmic and Cytoplasmic fractions; Top Pol1 degron; Bottom Pol2 degron; **a)** Protein-coding genes plotted on the same scale for all fractions; **b)** The 67 confirmed histone genes in the major Chromosome 6 and minor Chromosome 1 clusters from the NCBI Chr37 annotation, with H4C3 (red) and H4C12 (turquoise) circled; **c)** Twelve histone variant genes from outside of the major and minor clusters (CENPA, H2AJ, H2AX, H2AZ1, H2AZ2, H2BK1, H2BW1, H2BW2, H3-3A, H3-3B, H4-16, MROH2A); **d)** The 102 Chr37 genes with either RPL (large subunit) or RPS (small subunit) designations for ribosomal protein genes.

## References

1. Mortazavi A, Williams BA, McCue K, Schaeffer L, & Wold B (2008) Mapping and quantifying mammalian transcriptomes by RNA-Seq. Nat Methods 5:621–628.

2. Ponomarenko EA, et al. (2023) Workability of mRNA Sequencing for Predicting Protein Abundance. Genes 14.

3. Ma F, et al. (2019) A comparison between whole transcript and 3’ RNA sequencing methods using Kapa and Lexogen library preparation methods. BMC Genomics 20:9.

4. Moll P, Ante M, Seitz A, & Reda T (2014) QuantSeq 3′ mRNA sequencing for RNA quantification. Nature Methods 11:i-iii.

5. Core LJ, Waterfall JJ, & Lis JT (2008) Nascent RNA sequencing reveals widespread pausing and divergent initiation at human promoters. Science 322:1845–1848.

6. Mahat DB, et al. (2016) Base-pair-resolution genome-wide mapping of active RNA polymerases using precision nuclear run-on (PRO-seq). Nat Protoc 11:1455–1476.

7. Judd J, et al. (2020) A rapid, sensitive, scalable method for Precision Run-On sequencing (qPRO-seq). Protocolsio https://www.protocols.io/view/a-rapid-sensitive-scalable-method-for-precision-ru-3byl42p7ovo5/v1?step=13.

8. Churchman LS & Weissman JS (2012) Native elongating transcript sequencing (NET-seq). Current protocols in molecular biology / edited by Frederick M Ausubel [et al] Chapter 4:Unit 4 14 11–17.

9. Nojima T, et al. (2015) Mammalian NET-Seq Reveals Genome-wide Nascent Transcription Coupled to RNA Processing. Cell 161:526–540.

10. Rodriguez J, Menet JS, & Rosbash M (2012) Nascent-seq indicates widespread cotranscriptional RNA editing in Drosophila. Mol Cell 47:27–37.

11. Wuarin J & Schibler U (1994) Physical isolation of nascent RNA chains transcribed by RNA polymerase II: evidence for cotranscriptional splicing. Mol Cell Biol 14:7219–7225.

12. Weber CM, Ramachandran S, & Henikoff S (2014) Nucleosomes are context-specific, H2A.Z-modulated barriers to RNA polymerase. Mol Cell 53:819–830.

13. Schwalb B, et al. (2016) TT-seq maps the human transient transcriptome. Science 352:1225–1228.

14. Ntini E, Budach S, Vang Orom UA, & Marsico A (2023) Genome-wide measurement of RNA dissociation from chromatin classifies transcripts by their dynamics and reveals rapid dissociation of enhancer lncRNAs. Cell systems 14:906–922 e906.

15. Barski A, et al. (2007) High-resolution profiling of histone methylations in the human genome. Cell 129:823–837.

16. Buenrostro JD, Giresi PG, Zaba LC, Chang HY, & Greenleaf WJ (2013) Transposition of native chromatin for fast and sensitive epigenomic profiling of open chromatin, DNA-binding proteins and nucleosome position. Nat Methods 10:1213–1218.

17. Skene PJ & Henikoff S (2017) An efficient targeted nuclease strategy for high-resolution mapping of DNA binding sites. eLife 6:e21856.

18. Kaya-Okur HS, et al. (2019) CUT&Tag for efficient epigenomic profiling of small samples and single cells. Nat Commun 10:1930.

19. Yu AD & Rosbash M (2023) Butt-seq: a new method for facile profiling of transcription. Genes Dev 37:432–448.

20. Xu H, Nottingham RM, & Lambowitz AM (2021) TGIRT-seq Protocol for the Comprehensive Profiling of Coding and Non-coding RNA Biotypes in Cellular, Extracellular Vesicle, and Plasma RNAs. Bio Protoc 11:e4239.

21. Mayer A & Churchman LS (2016) Genome-wide profiling of RNA polymerase transcription at nucleotide resolution in human cells with native elongating transcript sequencing. Nat Protoc 11:813–833.

22. Wu W, Greene JE, Ahmad K, & Henikoff S (2026) KAS-CUT&Tag for direct mapping of transcription bubbles. Nat Struct Mol Biol.

23. Paropkari AD, Bapat PS, Sindi SS, & Nobile CJ (2023) A Computational Workflow for Analysis of 3’ Tag-Seq Data. Current protocols 3:e664.

24. Van Wely KH (2022) How to make the end of a gene, the simple way. Biocell 46:1453–1457.

25. Henikoff S, et al. (2023) Epigenomic analysis of Formalin-fixed paraffin-embedded samples by CUT&Tag. Nat Commun 14:5930.

26. Henikoff S & Henikoff JG (2026) Superabundant microRNAs are expressed from human ribosomal RNA promoters insulated by CTCF. Science Advances 12:eaec1451.

27. Kozomara A, Birgaoanu M, & Griffiths-Jones S (2019) miRBase: from microRNA sequences to function. Nucleic Acids Res 47:D155–D162.

28. Maleknia S, et al. (2025) Sex-specific dysregulation of exosomal non-coding RNAs drives multiple myeloma progression. Blood cancer journal 15:162.

29. Spector BM, Santana JF, Pufall MA, & Price DH (2024) DFF-ChIP: a method to detect and quantify complex interactions between RNA polymerase II, transcription factors, and chromatin. Nucleic Acids Res 52:e88.

30. Moss T & Stefanovsky VY (2002) At the center of eukaryotic life. Cell 109:545–548.

31. Moss T, Sibai DS, & Lessard F (2025) Interpreting the Origins and Functions of Noncoding RNAs From the Ribosomal Genes. J Cell Physiol 240:e70080.

32. Altman DG & Bland JM (1983) Measurement in medicine: the analysis of method comparison studies. The Statistician 32:307–317.

33. Henikoff S, et al. (2025) RNA polymerase II at histone genes predicts outcome in human cancer. Science 387:737–743.

34. Olthof AM, et al. (2026) Systems-level feedback loops maintain gene expression homeostasis following RNA polymerase II dosage perturbation. biorxiv 10.1101/2025.09.18.677100.

35. Sakhawala RM, et al. (2025) A noncanonical Pol III-dependent, Microprocessor-independent biogenesis pathway generates a germline-enriched miRNA family. Genes Dev.

36. Carter LM, et al. (2024) mRNA expression is co-regulated by non-nucleolar RNA polymerase I. *biorxiv* https://www.biorxiv.org/content/10.1101/2024.10.01.615958v1.

37. McGeary SE, et al. (2019) The biochemical basis of microRNA targeting efficacy. Science 366.

38. Geekiyanage H, Rayatpisheh S, Wohlschlegel JA, Brown R, Jr., & Ambros V (2020) Extracellular microRNAs in human circulation are associated with miRISC complexes that are accessible to anti-AGO2 antibody and can bind target mimic oligonucleotides. Proc Natl Acad Sci U S A 117:24213–24223.

39. Bustos MA, et al. (2024) Diagnostic miRNA Signatures in Paired Tumor, Plasma, and Urine Specimens From Renal Cell Carcinoma Patients. Clin Chem 70:261–272.

40. Yamamoto Y, et al. (2020) Highly Sensitive Circulating MicroRNA Panel for Accurate Detection of Hepatocellular Carcinoma in Patients With Liver Disease. Hepatology communications 4:284–297.

41. Usuba W, et al. (2019) Circulating miRNA panels for specific and early detection in bladder cancer. Cancer Sci 110:408–419.

42. Nelson C & Ambros V (2026) Multi-dimensional regulation of LIN-28 temporal expression dynamics in the C. elegans heterochronic gene cascade. Development 153.

43. Herdman C, et al. (2017) A unique enhancer boundary complex on the mouse ribosomal RNA genes persists after loss of Rrn3 or UBF and the inactivation of RNA polymerase I transcription. PLoS Genet 13:e1006899.

44. Valeriano O, et al. (Cooperative CTCF-nucleosome oligomerization stabilizes chromatin loop anchors. *biorxiv* doi: 10.64898/2026.02.06.704447.

45. Zentner GE, Balow SA, & Scacheri PC (2014) Genomic characterization of the mouse ribosomal DNA locus. G3 4:243–254.

46. Jeffery CJ (2003) Moonlighting proteins: old proteins learning new tricks. Trends Genet 19:415–417.

47. Kaushal A, et al. (2021) CTCF loss has limited effects on global genome architecture in Drosophila despite critical regulatory functions. Nat Commun 12:1011.

48. Almansour F, et al. (2026) TAD boundaries and gene activity are uncoupled. eLife 15.

49. Geisler MS, Kemp JP, Jr., & Duronio RJ (2023) Histone locus bodies: a paradigm for how nuclear biomolecular condensates control cell cycle regulated gene expression. Nucleus 14:2293604.

50. Henikoff S, Eisenman RN, & Ahmad K (2026) Hypertranscription: The invisible hand in cancer epigenetics. Epigenetics Chromatin 19:47.

51. Ahmad K, et al. (2026) Cell-cycle-dependent repression of histone gene transcription by histone H4. Nat Struct Mol Biol 33:145–156.

52. Roth JS, et al. (2026) PRMT5 activity sustains histone production to maintain genome integrity. Nat Commun In press:https://www.nature.com/articles/s41467-41026-78671-x.

53. Tessadori F, et al. (2017) Germline mutations affecting the histone H4 core cause a developmental syndrome by altering DNA damage response and cell cycle control. Nat Genet 49:1642–1646.

54. Buenrostro JD, Wu B, Chang HY, & Greenleaf WJ (2015) ATAC-seq: A Method for Assaying Chromatin Accessibility Genome-Wide. Current protocols in molecular biology/ *edited by* Frederick M Ausubel *[et al]* 109:21 29 21-21 29 29.

